# Many protein complexes transitioned from homo- to hetero-oligomeric assemblies following eukaryogenesis

**DOI:** 10.64898/2026.12.18.775354

**Authors:** Zoya T. Ansari, Mo Guo, Daryl R. Barth, Brett J. Baker, Y. Jessie Zhang, Edward M. Marcotte

## Abstract

The formation of the first eukaryotic cells from an archaeal host and at least one bacterial mitochondrial donor implies some degree of tolerance for retaining extra copies of homologous genes, either through neutral processes or by reduced selective pressure to minimize genome sizes. This tolerance manifests in modern-day eukaryotes as larger genomes, expanded gene families, and higher rates of multidomain and repeat-containing proteins than for prokaryotes. Multi-protein complexes also exhibit a similar trend, where many large prokaryotic complexes form by homo-oligomerization of 1 or 2 proteins. However, their eukaryotic homologs can comprise expanded gene families that assemble heterologously into the same approximate 3D arrangement as their prokaryotic homologs, but with specialized or differentiated subunits, such as for the eukaryotic 20S proteasome (>14 unique subunits) and the DNA replication licensing MCM complex (6 unique subunits) both forming similar structures to their prokaryotic homologs (1-2 unique subunits). We conducted a bioinformatics search to document the extent of this phenomenon, including in Asgard archaea descended from the ancestral host of eukaryotes, and found that the switch from homo- to hetero-oligomerization accompanying eukaryogenesis is reasonably widespread among large, pseudo-symmetric protein complexes, although clear counterexamples are evident. For one predicted case in Asgard archaea, we used size exclusion chromatography and cryo-electron microscopy to experimentally confirm that the Commander complex COMMD core in Lokiarchaeales forms a homo-octameric ring, in contrast to the eukaryotic heterodecameric core of 10 distinct subunits, that nonetheless maintains deeply conserved COMMD subunit packing contacts. While this overall trend could in principle arise from purely neutral evolutionary processes, a net result is that prokaryotic systems are characterized by simply-encoded systems with reduced genomic loads, while eukaryotes tend to diverge and specialize subunits to elaborate their multi-protein assemblies.

**Graphical Abstract:** 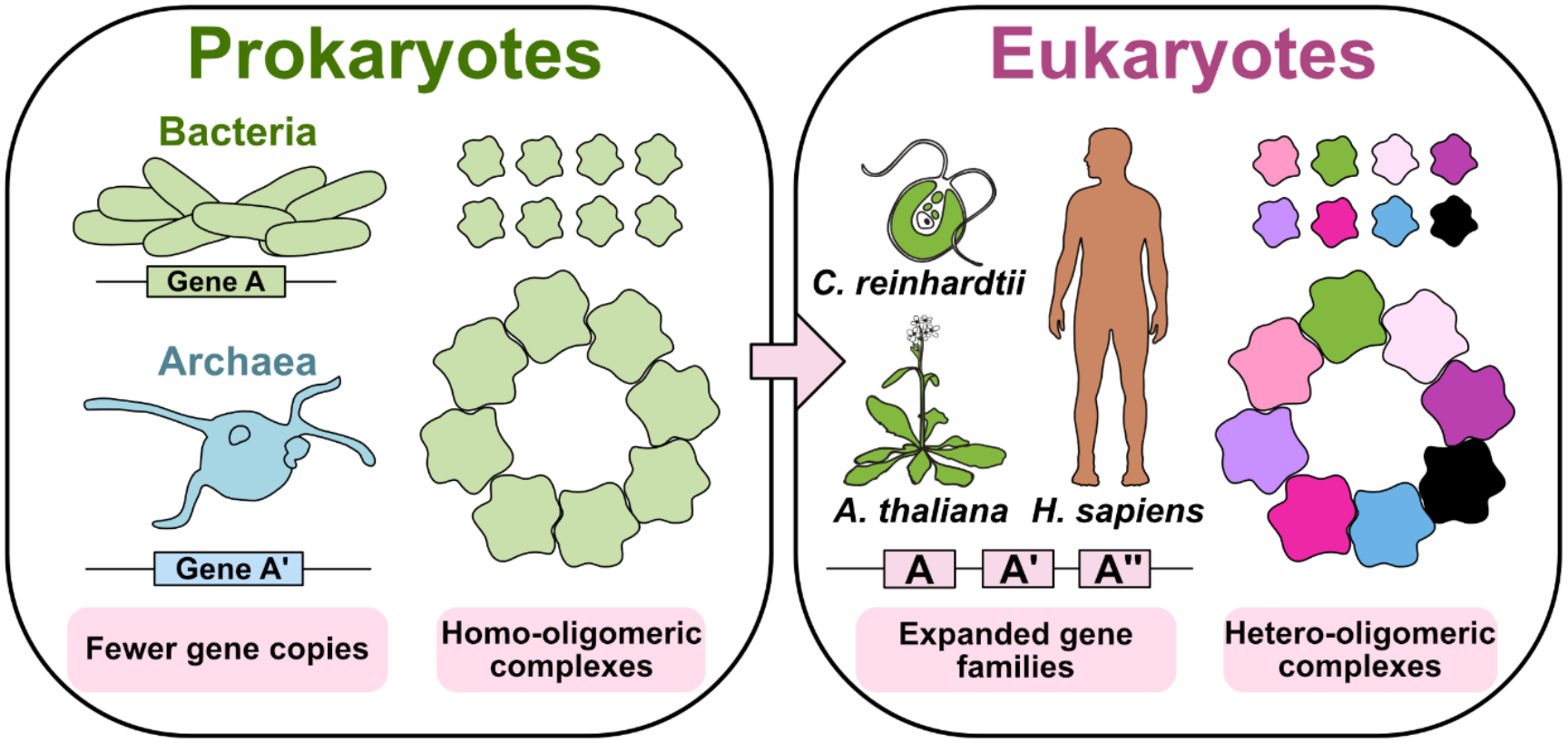

## Introduction

The development of eukaryotic life from prokaryotic ancestors marks a major transition in evolution of life on our planet. Current models assert the formation of the first eukaryotic common ancestor coinciding with endosymbiosis at least one alphaproteobacterial donor by an archaeal host [1,2]. This is supported by the discovery of Asgardarchaeota, a recently identified phylum within archaea whose members possess genes encoding for numerous eukaryotic signature proteins (ESPs) [3]. In recent years there has been extensive genomic sampling of these archaea making it possible to trace the gene families from ancestral Asgards to modern eukaryotes to map the evolution of eukaryogenesis and how they are reflected in modern protein assemblies.

The evolution of eukaryotic life was generally marked by a shift to larger, less compact genomes [4]. Prokaryotes with large population sizes have been demonstrated to undergo purifying selection forces that result in the purging of deleterious alleles [5,6] and can maintain compact genomes. In contrast, investigations into genetic drift have demonstrated that eukaryotic genomes tend to have increased transposable elements, large intronic regions, and gene copies [4,5], the latter resulting from forces such as constructive neutral evolution [7,8]. The retention of these paralogous genes results in a general expansion and diversification of orthologous groups (OGs) in modern eukaryotes.

As gene families expand across eukaryotic lineages, the effects of this expansion are reflected in the physical assemblies of the encoded eukaryotic proteins [9–11]. Multiple gene copies allow for genes to diverge from their original functionality, such as by acquiring new functionalities (neofunctionalization) and increasing specialization (subfunctionalization) [12]. With respect to protein complexes, a transition has been observed accompanying eukaryogenesis from homo-oligomeric assemblies in prokaryotes to hetero-oligomeric ones in eukaryotes [13,14] (**Figure 1**). However, despite this shift, hetero-oligomeric assemblies often retain similar structure and core functionalities to their homo-oligomeric counterparts, and can be favored even in the absence of a fitness advantage over the homo-oligomeric assemblies [7,15–17]. Notable instances of this include the minichromosome maintenance (MCM) helicase [18,19], the Like-Sm (LSM) RNA binding domain [20,21], and the core particle of the 20S proteasome [22,23].

**Figure 1.**
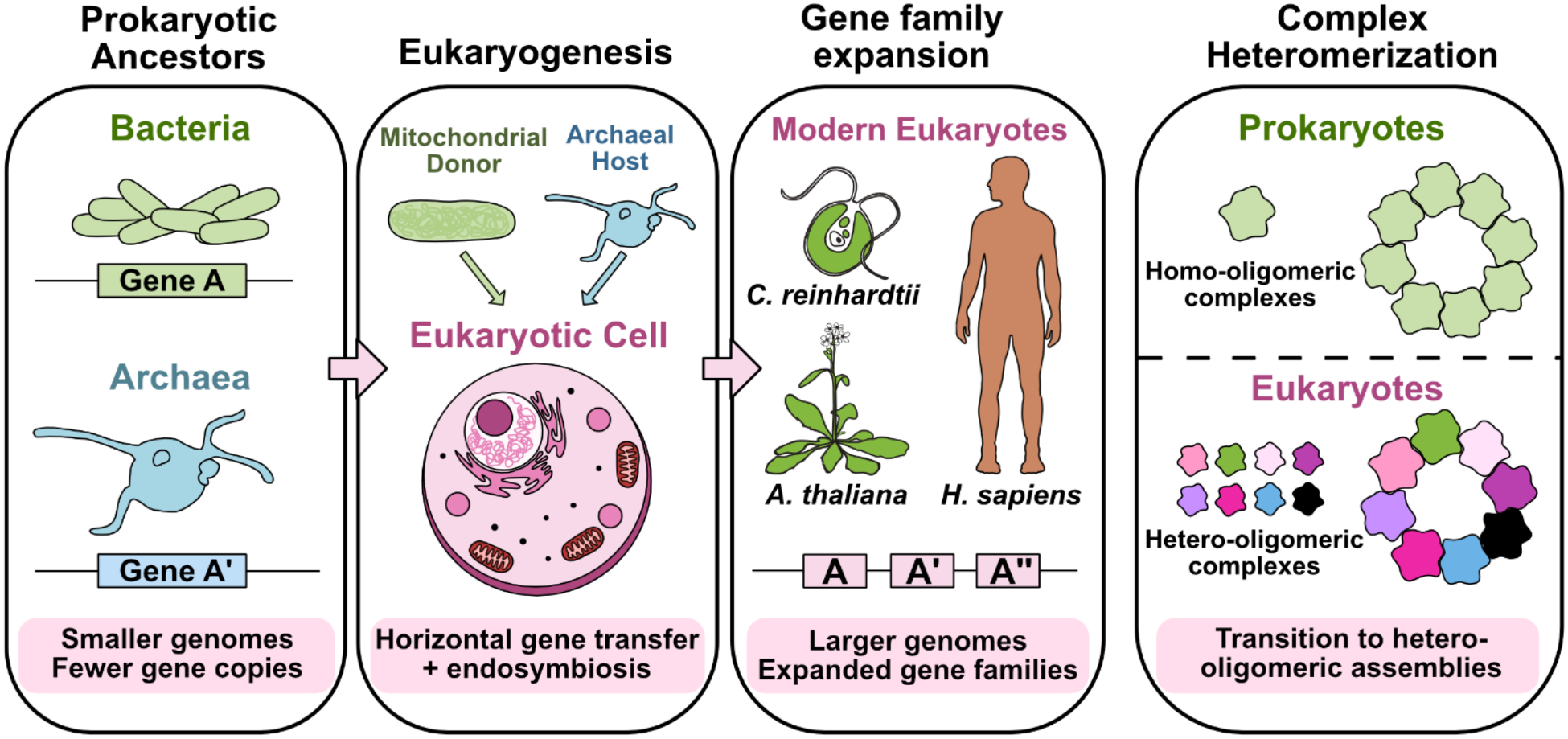
Genome expansions accompanying eukaryogenesis allow for protein complex heteromerization.

Here, we sought to further investigate this trend by systematically identifying protein complexes that have transitioned from homo-oligomeric to hetero-oligomeric assemblies following eukaryogenesis, and to specifically investigate Asgard archaea, the closest living prokaryotic relatives of eukaryotes and which are believed to be descendants of the host cell that gave rise to eukaryotes [24]. To this end, we developed a computational framework that uses eggNOG orthology assignments [25] to map gene expansion from universal orthologous groups (rootOGs) to descendant prokaryotic and eukaryotic orthologous groups (prokOGs and eukOGs). In this way, candidate protein complexes associated with rootOGs that have expanded more in eukaryotes can be evaluated for this trend. This approach was applied to various representative pairs of prokaryote and eukaryote organisms and successfully recovered numerous well-documented instances, including the 20S proteasome and MCM helicase.

We examined this trend in Asgard archaea, finding numerous additional examples, and focused especially on the Commander complex, which is widely conserved across eukaryotes, where it plays key roles in endosomal trafficking [26] and is notable for containing a core structure comprised of 10 COMMD family homologs (COMMD1-10) that hetero-decamerize [27,28]. While the full Commander complex is not present in prokaryotes, COMMD homologs have been identified in several prokaryotic species [3,29]. The COMMD ring follows the previously described trend by transitioning from a homo-octameric ring in prokaryotes [29] to a hetero-decameric ring in eukaryotes [27,28,30]. However, the configuration of this ring in Asgard Archaea was previously unknown. In this study, the structure of the Lokiarchaeales COMMD ring was determined by cryogenic electron microscopy (cryoEM) to 4.2 Å resolution, revealing it to be a homo-octameric ring. Taken together, these computational and biochemical analyses demonstrate broad support that many protein complexes underwent a transition towards heteromeric assemblies following eukaryogenesis.

## Results

### Paralogs derived from the same ancestral root preferentially interact

Prior to identification of protein complexes, we first considered the extent to which paralogous genes derived from the same ancestral rootOG physically interact, a trend expected based on surveys of experimentally determined protein structures [31] and from functional [32], genetic [33], and evolutionary [34] considerations. We calculated observed protein-protein interaction (PPIs) densities (PPIDs) for genes derived from the same rootOG and compared these values to PPIDs under a randomized null model. Here, PPI densities were calculated per rootOG as the number of known, unique PPIs divided by total possible unique PPIs, and null models were generated by randomly shuffling the root-gene or root-eukOG associations 50,000 times while preserving the number of associations per rootOG **(Figure 2A)**.

**Figure 2.**
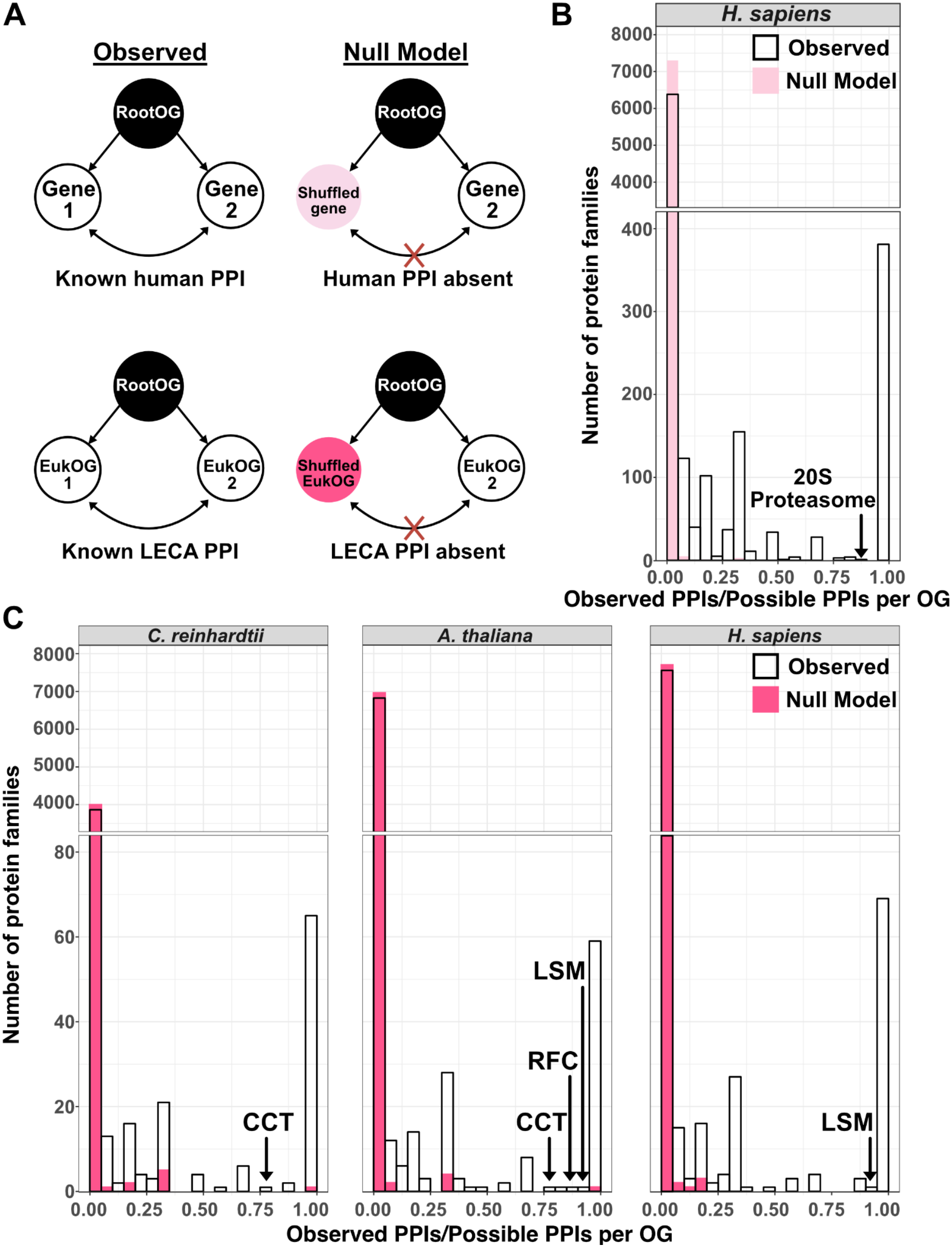
Paralogs interact at higher rates than expected by chance. **(A)** Conceptual overview of paralogous gene analysis. **(B)** PPID calculations for *H. sapiens* genes. **(C)** PPID calculations for *C. reinhardtii*, *A. thaliana*, *H. sapiens* genes.

First, PPIDs were calculated for human protein interactions using known interactions from the huMAP 3.0 database [35]. At the gene level, 14.9% (1092/7316) of rootOGs exhibited non-zero PPI densities with a false discovery rate (FDR) of 7.7% (84/1092). Of the observed instances, 34.8% (380/1092) of rootOGs exhibited the maximal score of 1, indicating that all known pairwise interactions were observed between proteins deriving from the same ancestral rootOG **(Figure 2B)**. Examples of protein complexes that were recovered as having high PPID scores included the RFC clamp loader (PPID = 1.0) and 20S Proteasome (PPID = 0.86), known heteromeric assemblies of paralogous proteins. Taken together, this analysis demonstrates that paralogous human genes preferentially interact substantially more than expected by random chance.

This analysis was also performed at the root eukaryotic (eukOG) level using *C. reinhardtii*, *A. thaliana*, and *H. sapiens* PPI’s from a large experimental dataset of deeply conserved eukaryotic protein interactions (LECAmap [36]). This analysis showed similar results to the trends observed from the human-only PPI data (**Figure 2C)**. Across species, a large proportion of the non-zero PPID scores had the maximal score of 1, with 45.5% (65/143) in *C. reinhardtii*, 39.5% (60/152) in *A. thaliana*, and 42.7% (70/164) in *H. sapiens*. (The corresponding FDRs for each species were 14.7% (21/143), 9.2% (14/152), and 10.4% (17/164), respectively.) Additionally, for all three species, known heteromeric assemblies were recovered in each species with high PPID scores (PPID ≥ 0.9), including the MCM helicase, LSM complex, 20S Proteasome, and RFC clamp loader. This demonstrates that proteins within expanded gene families interact preferentially, shown both at the level of human proteins as well as at the root of the eukaryotic tree, with the caveats that different choices of null models might affect the specific scores and enrichments observed in both analyses.

### The MCM complex transitioned to heteromeric assemblies following eukaryogenesis

The minichromosome maintenance (MCM) hexameric helicase is a well-known example to demonstrate the transition from homo-oligomeric to hetero-oligomeric assemblies. In prokaryotes, the MCM hexameric ring is composed of six copies of a single protein (MCM) [18], whereas in eukaryotes it is composed of single copies of six distinct paralogs [19]. Despite these differences in assembly, the overall structures of the prokaryotic MCM in *S. solfataricus* and the eukaryotic MCM in *H. sapiens* are well-conserved **(Figure 3A)**.

**Figure 3.**
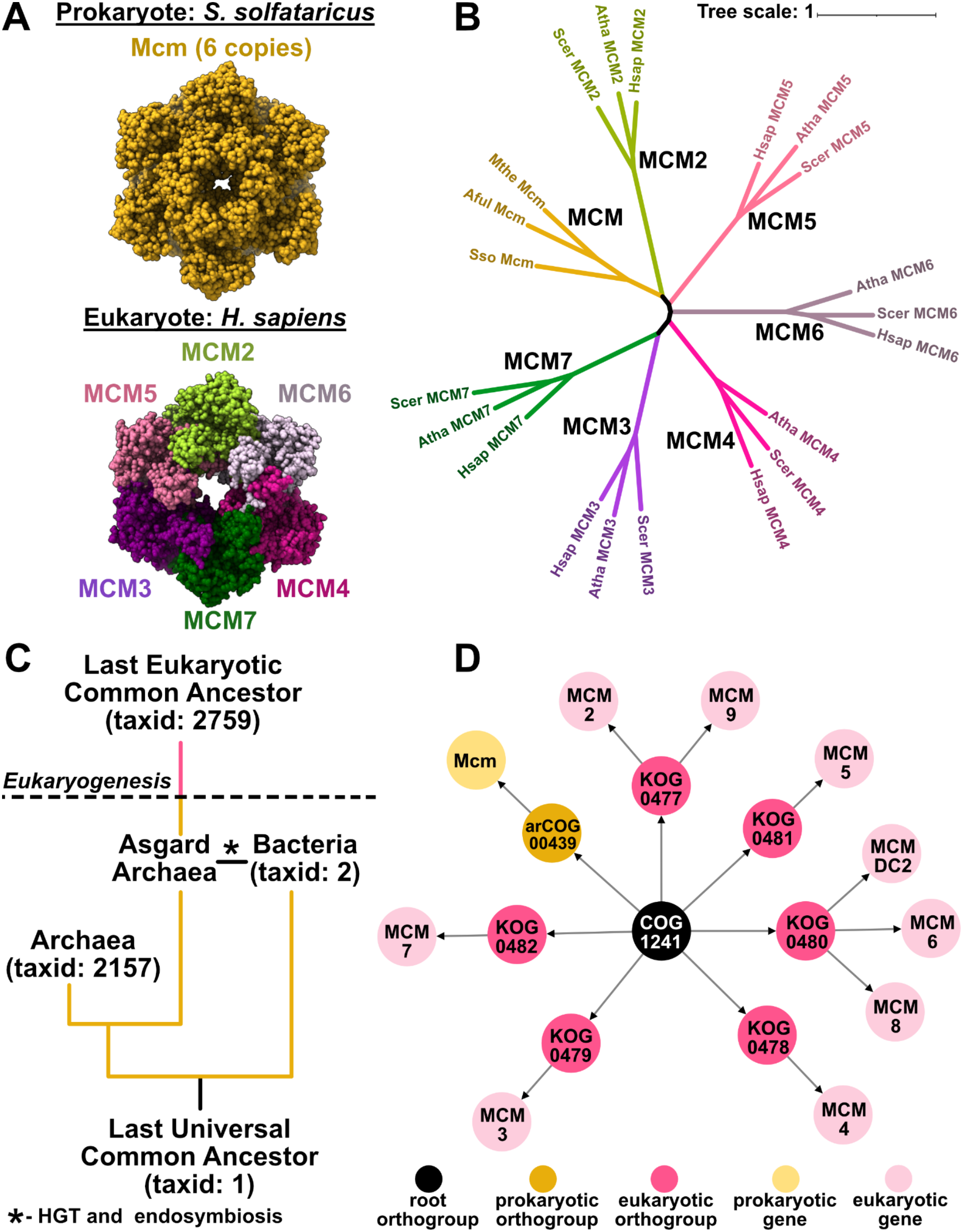
The MCM helicase transitioned to hetero-oligomeric assemblies following eukaryogenesis. **(A)** Top: MCM ring in prokaryotes (*S. solfataricus*; PDB 8EAF) Bottom: MCM ring in eukaryotes (*H. sapiens*; PDB 8S0A). **(B)** Gene-species tree of 3 eukaryotic species (*S. cerevisiae, A. thaliana, H. sapiens*) and 3 prokaryotic species (*M. thermautotrophicus, A. fulgidus, S. solfataricus*). **(C)** Conceptual overview of eukaryogenesis **(D)** Algorithm-identified heteromerization of MCM ring in a prokaryote-eukaryote pairing (*S. solfataricus-H. Sapiens)*.

To further outline the effects of genome expansion on the evolution of the MCM helicase, phylogenetic analysis [37,38] was performed using three eukaryotic species (*H. sapiens*, *A. thaliana*, *S. cerevisiae*) [22,39–41] and three prokaryotic species (*A. fulgidus*, *M. thermautotrophicus*, and *S. solfataricus*) [42–44] to create an unrooted gene-species tree. Based on this analysis, it is evident that the eukaryotic MCM paralogs (MCM 2-7) cluster by gene, rather than by species, unlike the prokaryotic MCM genes in archaea that cluster amongst themselves **(Figure 3B)**. These data are a reflection of the concept that ancestral MCM genes diverged into prokaryotic lineages and also expanded into paralogous families accompanying eukaryogenesis [24]. These gene family expansions can be mapped at least to the last eukaryotic common ancestor (LECA) and persist in modern eukaryotes **(Figure 3C)**.

### A graphical algorithm detects well-characterized instances of complex heteromerization

Because of the tendency for paralogous genes to preferentially interact, we can use a simple phylogenetic-based graphical algorithm to identify potential instances of protein complexes transitioning to hetero-oligomeric assemblies. Such an algorithm, based only on available gene sequences and computed phylogeny rather than current limited sets of PPI measurements, should in principle allow for the identification of candidate examples that can be subsequently tested. We therefore modeled gene-orthogroup associations (precomputed by the eggNOG database) as a graph, with genes and orthogroups as nodes connected by edges denoting “belongs to” relationships. We then searched for subgraphs (defined by rootOGs) that could potentially correspond to instances of complex heteromerization in prokaryote-eukaryote pairings. When applied to these pairings, the algorithm determines if a single rootOG has expanded more in the eukaryote (≥4 euKOGs) than in the prokaryote (≤3 prokOGs) lineages being compared, and highlights the associated protein complex as a possible instance of hetero-oligomeric transition. Note that the algorithm is unaware of PPI data, which must be evaluated post-hoc, either by comparison to literature data, experimentally determined, or predicted using 3D structure prediction [45]. When applying this approach to the *S. solfataricus-H. sapiens* pair, the MCM helicase was positively identified **(Figure 3D)**, along with 29 other protein complexes (FDR=6.90%) and highlighted that the initial rootOG (COG1241) did not expand in *S. solfataricus* compared to a 6 eukOG expansion in humans.

Given that this approach was both simple and recovered control cases such as the MCM complex, we next applied the algorithm to several additional prokaryote-eukaryote pairings. We recovered several additional well-characterized homo-oligomeric to hetero-oligomeric transitions. Initially, H. sapiens was used as the eukaryotic species and paired with two bacterial species (*P. aeruginosa* and *M. tuberculosis*) and one archaeal species (*T. acidophilum*).

In the *P. aeruginosa*-*H. sapiens* pairing 23 expanded gene families (FDR=17.39%) were identified. As an example, of the 23 rootOGs in the observed model, **Figure 4A** highlights the rootOG COG0468, which corresponds to the recA filament in prokaryotes and the XRCC3 complex in eukaryotes. This complex is well-documented as having undergone a hetero-oligomeric transition. In *P. aeruginosa*, multiple copies of the recA protein assemble together to create long repeating filaments [46], whereas in *H. sapiens* multiple paralogs of Rad51-A form long hetero-oligomeric filaments [47] .

**Figure 4.**
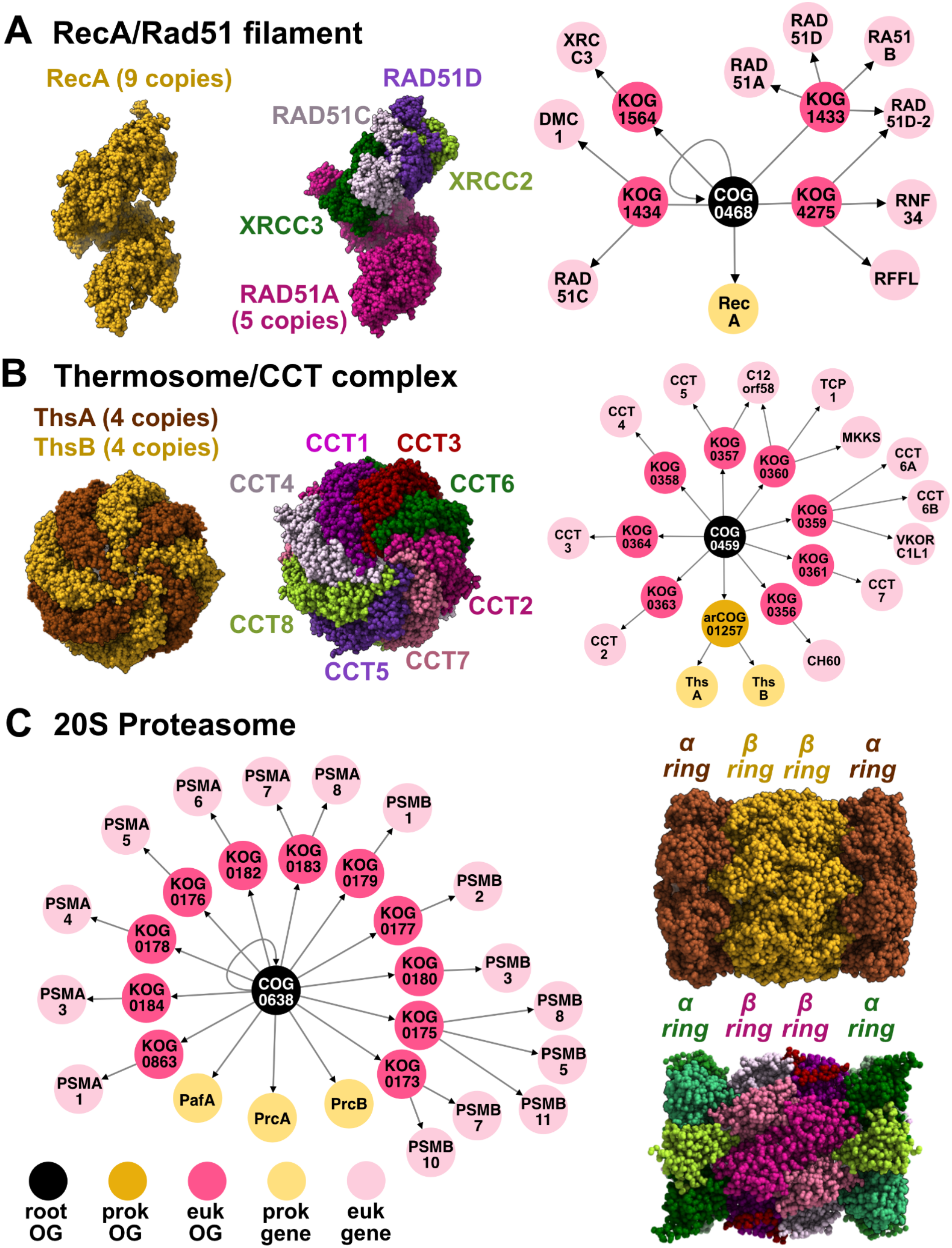
A simple graphical algorithm helps prioritize candidate homo-to-heteromeric transitions. **(A)** Analysis of the prokaryotic RecA filament (*P. aeruginosa*; PDB 8S70) and homologous eukaryotic XRCC3 filament (*H. sapiens*; PDB 9SVX). **(B)** Analysis of the prokaryotic thermosome (*T. acidophilum*; PDB 1A6D) and homologous eukaryotic CCT complex (*H. sapiens*; PDB 7LUM). **(C)** Analysis of the core proteasome in prokaryotes (*M. tuberculosis*; PDB 5LZP) and eukaryotes (*H. sapiens*; PDB 6MSG).

This algorithm was then applied to the *T. acidophilum*-*H. sapiens* pair, in which 30 protein complexes (FDR=10.00%) were identified. **Figure 4B** highlights the rootOG (COG0459), associated with the thermosome/CCT chaperonin complex. This complex forms a 16-membered protein assembly in both prokaryotes and eukaryotes, but exhibits a higher level of complexity in eukaryotes. In *T. acidophilum*, this complex consists of 2 hetero-octameric rings, each containing 4 copies of alpha and beta subunits (THSA and THSB) [23], whereas in *H. sapiens* this assembly consists of 2 hetero-octameric rings comprised of eight distinct subunits (CCT1-8) [48].

Finally, the *M. tuberculosis-H. sapiens* pairing was analyzed, with the largest subgraph recovered being the 20S proteasome (COG0638) (**Figure 4C**). This complex consists of two copies each of heptameric alpha and beta rings in a barrel structure [22,49], comprising 28 subunits in all. In *M. tuberculosis*, the 20S proteasome consists of 2 sets of homoheptameric alpha and beta rings encoded by two genes (PRCA and PRCB) [23]. Contrastingly, in *H. sapiens* these rings are heteroheptameric, encoded by 14 paralogous genes in the simplest case (PSMA1-7 and PSMB1-7) [22], with alternative subunits incorporated in specialized proteasomes, such as the immunoproteasome, which substitutes PSMB1, 2, and 5 for PSMB8, 9, and 10 [50,51]. This protein complex was identified with 27 other protein complexes with a FDR of 14.81% (4/27). After establishing the efficacy of the approach using *H. sapiens*, the use of this algorithm was expanded to two other eukaryotic species, *A. thaliana* (FDR = 15.38 - 29.92%) and *T. thermophila* (FDR = 5.26 - 22.22%). Across all such pairings, **Table 1** documents 14 well-documented transitions to heteromeric assemblies, based on available literature evidence supporting the protein assemblies (**Supplemental Table 1**).

**Table 1.** Examples of protein complexes transitioning from homo- to hetero-oligomerization in eukaryotes. Supporting references are provided separately in Supplementary Table 1.

| **Protein Complex** | **Typical Prokaryotic Architecture** | **Typical Eukaryotic Architecture** | **Root EggNOG Orthogroup** | **Found by Subgraph Algorithm?** |
|---|---|---|---|---|
| **Serine palmitoyltransferase** | Homodimer of 2 identical subunits | Heterodimer of 2 distinct subunits | COG0156 | Yes |
| **GINS DNA replication complex** | Dimer of heterodimers, 2 distinct subunits | Heterotetramer of 4 distinct subunits | COG0456 | Yes |
| **Thermosome (archaea) or CCT/TRiC chaperonin (eukaryotes)** | Hexadecamer with 2 rings of 8 subunits, either homomeric or composed of 2 distinct subunits | Hexadecamer with 2 rings of 8 distinct subunits | COG0459 | Yes |
| **Clamp loader / Replication Factor C** | Bacteria: 3 identical γ subunits + 2 distinct δ subunits<br>Archaea: 4 identical RFCS subunits + 1 RFCL subunit | Heteropentamer of 5 distinct subunits | COG0470 | Yes |
| **20S proteasome core complex** | 28-mer with 2 rings of 7 identical α subunits + 2 rings of 7 identical β subunits | 28-mer with 2 rings of 7 distinct α subunits + 2 rings of 7 distinct β subunits | COG0638 | Yes |
| **Minichromosome Maintenance (MCM) complex** | 1 or 2 homohexamers with 6 identical subunits | 1 or 2 heterohexamers with 6 distinct subunits | COG1241 | Yes |
| **Lsm (Sm-like) protein complexes** | Homohexamer or homoheptamer with 6 or 7 identical subunits | Heteroheptameric ring of 7 distinct subunits | COG1958 | Yes |
| **RecA (bacteria) / RadA (archaea) / RAD51 or XRCC3 (eukaryotes)** | Forms homomeric helical filament on ssDNA with ~6 identical monomers per turn | Forms homo- and hetero-oligomeric filament on ssDNA with ~6 monomers per turn, up to 6 distinct subunits | COG0468 | Yes |
| **MutS complex** | Homodimer of 2 identical subunits | Heterodimer of 2 distinct subunits | COG0249 | Yes |
| **Commander/CCC COMMD core** | Homooctamer or homodecamer of 8 or 10 identical subunits | Heterodecamer of 10 distinct subunits | N/A | No |
| **Exosome** | Hexamer of 3 heterodimers (2 distinct subunits) + homo or hetero trimer of 1-2 distinct RNA-binding subunits | Heterononamer of 6 distinct RNase subunits and 3 distinct RNA-binding subunits | N/A | No |
| **Prefoldin** | Heterohexamer of 2 identical α subunits + 4 identical β subunits | Heterohexamer of 2 distinct α subunits + 4 distinct β subunits | N/A | No |
| **19S proteasome ATPase complex** | Archaea: Homohexamer of 6 identical subunits | Heterohexamer of 6 distinct subunits | N/A | No |
| **GMP Synthetase** | Homodimer of 2 identical subunits | Heterohexamer of 2 distinct α subunits + 4 distinct β subunits | N/A | No |

### Surveying Asgard archaea to identify transitions towards hetero-oligomeric assembly

Modern Asgard archaea are thought to be descendants of the original host cells for eukaryogenesis, and hence are phylogenetically closer to extant eukaryotes than other prokaryotes. Hence, we next considered the application of our graphical analysis to Asgards, asking especially if the tendency of Asgards to possess Eukaryotic Signature Proteins might reveal additional instances of homomeric to heteromeric transitions. In order to apply our algorithm (because the eggNOG database lacks many annotations for Asgards), we turned to orthogroups defined specifically for “isomorphic” Eukaryotic Signature Proteins based on matching predicted 3D structures, rather than sequences, to better define these deeply divergent proteins that share high structural and functional similarity to eukaryotic proteins despite having very low sequence similarity [52]. Four Asgard archaeal species were analyzed and independently paired with the three earlier described eukaryotic species (*A. thaliana*, *H. sapiens*, and *T. thermophilus*). The algorithm identified multiple instances of complex heteromerization in Lokiarchaeales (17 - 21 complexes, FDR=11.76 - 28.57%), Helarchaeales (16 - 22 complexes, FDR=12.50 - 31.38%), Hekaarchaeota (19 - 28 complexes, FDR=7.14 - 15.38%), and Thorarchaeia (20 - 24 complexes, FDR=13.64 - 29.17%).

Among these instances, we recovered many of the well-documented examples from **Table 1**, including the 20S proteasome, MCM helicase, RFC clamp loader, CCT complex, and LSM complex. However, this analysis also found additional cases, such as the presence of the MutS complex in Asgard archaea, highlighting the rootOG associated with MutS (COG0249) in all four Asgard archaeal species that were analyzed (**Figure 5A**). This protein complex also follows the previously described trend and often assembles as a heterodimer in eukaryotes [53] and a homodimer in prokaryotes [54]. To further investigate the assembly of this protein complex, which is currently unknown in Asgard archaea, we used AlphaFold3 [45] to predict the structure resulting from 2 copies of the MutS homolog in Lokiarchaeales. The resulting prediction strongly supported a homodimer that resembled the MutS heterodimer in *H. sapiens* with a reasonable interface predicted TM-score (ipTM = 0.65) and a highly confident minimum predicted aligned error (PAE) score of 3.09 Å between the subunits.

**Figure 5.**
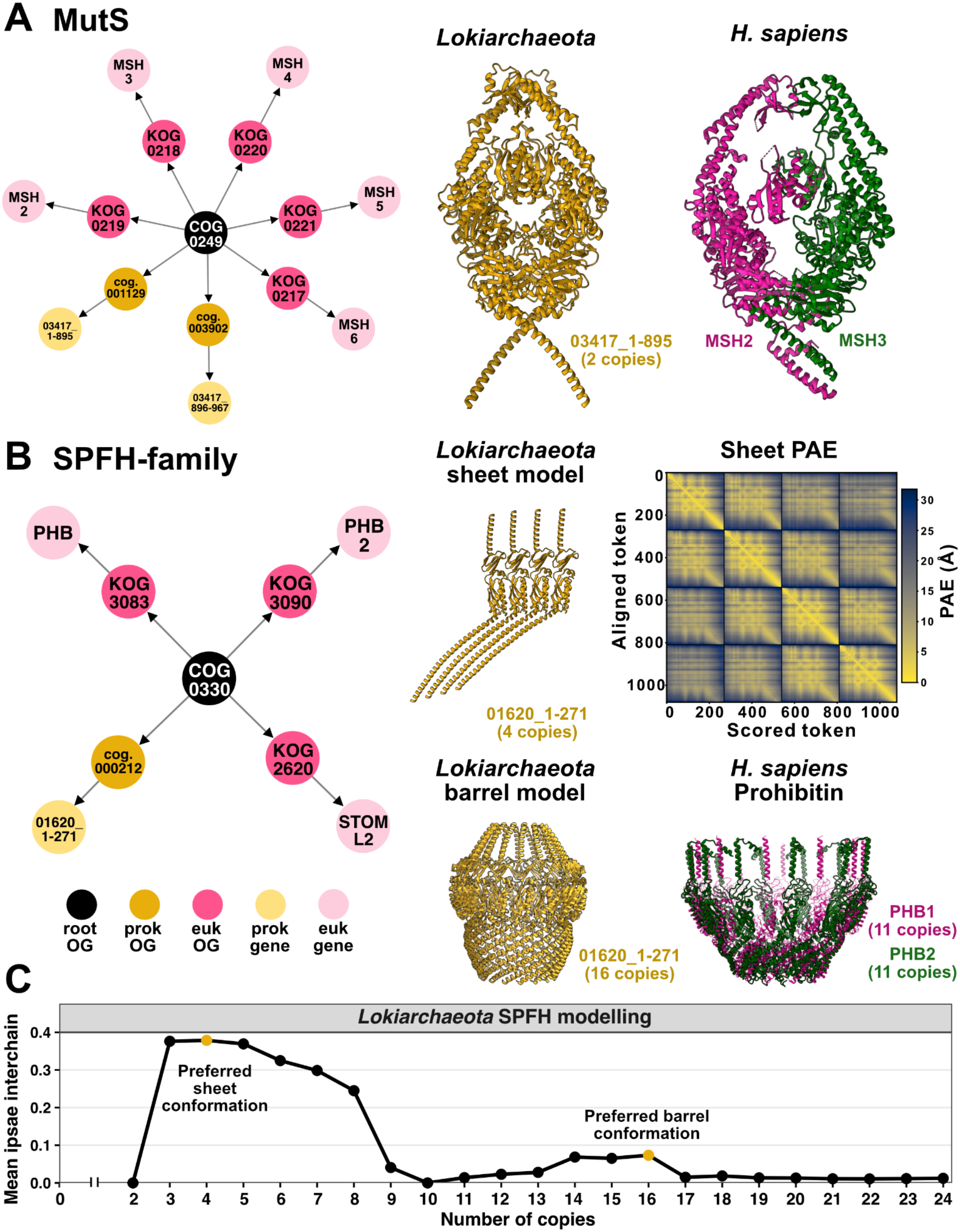
Asgard archaeal MutS and SPFH protein complexes are likely to be homo-oligomeric in contrast to eukaryotic orthologs. **(A)** Algorithm-identified heteromerization of MutS in Lokiarchaeales-*H.sapiens* pairing (Left: Predicted structure of MutS in Lokiarchaeales, right: MutS in *H. sapiens*; PDB: 3THX). **(B)** Modelling of SPFH protein identified in Lokiarchaeales (Top: Predicted sheet structure with associated confidence scores, Bottom: Predicted barrel structure compared to Probihitin complex in *H. sapiens*; PDB: 9O6S). **(C)** Mean interchain ipSAE scores for predicted MutS structures in Lokiarchaeales.

Notably, we also detected examples of oligomeric state varying across species, as for the Asgard orthologs of the prohibitin/stomatin protein family (COG0330). For example, in 3 Asgards, we observed either one or two Asgard orthologs of the *H. sapiens* SPFH-family proteins (**Figure 5B**). In eukaryotes, these assemblies are often formed by multiple copies of heterodimers to create large protein complexes. Common examples of these assemblies include Prohibitin (11 heterodimers, each comprised of one PHB1 and one PHB2 protein) [55] and Flotillin (22 heterodimers, each comprised of one FLOT1 and one FLOT2 protein) [56]. Stomatins are also included in this family and often form large homo-oligomeric structures [57], departing from the typical hetero-oligomeric assembly. In prokaryotes, the assembly of SPFH-family associated complexes are less defined with most characterization centered around the *E. coli* HflK/C complex, which is composed of 22 hetero-dimers, and the prokaryotic homologs of Prohibitin [58,59].

To gain insight into the Asgard orthologs of these genes, we focused on the single ortholog in Lokiarchaeales of the SPFH-family proteins (COG0330) and used AlphaFold3 [45] to predict homo-oligomeric assemblies containing 2-24 copies of this protein. The resulting predictions were then scored by mean inter-chain ipSAE scores [60], which correspond approximately to ipTM scores but are calculated only from confidently predicted amino acid residue pairs, thus removing variation introduced from disordered or poorly predicted regions [60]. This analysis suggested that the preferred state of this protein complex in Lokiarchaeales was most likely to be a sheet-like conformation, with a homo-tetrameric assembly scoring highest for mean inter-chain ipSAE (0.38) (**Figure 5C**). This appears to be a departure from the typical barrel conformation of the SPFH proteins. As protein copy increased, ipSAE scores dropped dramatically and structures converted to barrel-like morphologies at approximately nine protein copies. We observed some preference for a 16-membered barrel complex, albeit not strongly supported by the AF3 confidence scores, resembling the homo-oligomeric eukaryotic stomatin complex more so than the higher order hetero-oligomeric prohibitin and flotillin complexes. Thus, modeling suggests that Lokiarchaeales may possess a homo-oligomeric SPFH-like protein capable of assembling into higher order assemblies, but whose precise structure will require experimental determination, in contrast to the mix of homo- and hetero-oligomeric assemblies in eukaryotes.

### Lokiarchaeales COMMD monomers assemble into a homo-octameric ring

The Commander membrane trafficking complex in eukaryotes consists of multiple members including the 10-membered hetero-oligomeric COMMD ring [26]. While the complete Commander complex is not present in prokaryotes, homologs of the COMMD ring have been shown to form a homo-octameric ring in bacteria and archaea [61]. Given this, the COMMD ring follows the trend toward heteromerization. COMMD is also of interest as it represents a case where our graphical algorithm failed, as current orthogroup definitions map COMMD paralogs into different root ortholog families, despite clear phylogenetic and structural evidence for the homology of the subunits, as illustrated in the phylogenetic tree of **Figure 6A**, which shows eukaryotic COMMD paralogs clustering by paralogous gene family rather than species, while prokaryotic COMMD sequences cluster together. However, the structure of the COMMD ring in Asgard archaea remained previously unknown and has been suggested to oligomerize into either a homo-octamer or a homo-decamer [3]. Hence, we sought to experimentally determine its oligomeric state to evaluate how it compared with its eukaryotic orthologs.

**Figure 6.**
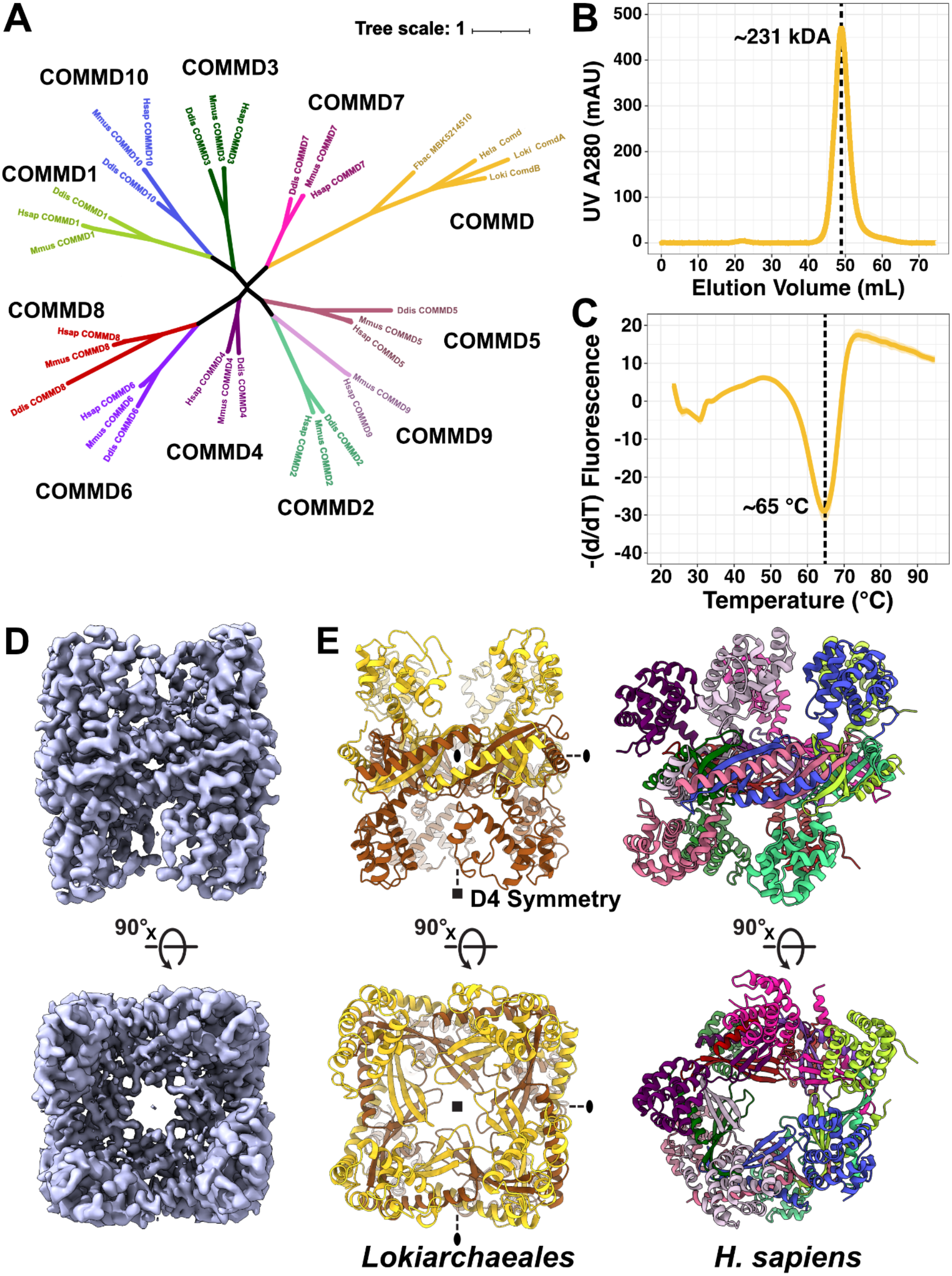
The Lokiarchaeales COMMD ring is homo-octameric in contrast to the eukaryotic hetero-decamer. **(A)** Gene-species tree of the COMMD ring in 3 eukaryotic species (*D. discoideum*, *M. musculus*, *H. sapiens*) and 3 prokaryotic species (*F. bacterium*, Helarchaeales, Lokiarchaeales). **(B)** Size exclusion chromatography shows homo-oligomeric state **(C)** Differential scanning fluorimetry shows stable conformation of homo-oligomer **(D)** Cryo-EM structure of Lokiarchaeales ComdA homooctamer compared to with the *H. sapiens* COMMD heterodecamer, as it occurs in the endosomal Commander complex (PDB 8F2U).

We cloned a representative Lokiarchaeales COMMD protein (ComdA; see Methods) and recombinantly expressed it in *E. coli*, then affinity purified the protein and characterized its oligomeric state to test for homo-oligomerization. Purified ComdA was first analyzed using size exclusion chromatography (SEC), which indicated a single peak corresponding to a molecular weight of 231 kDa (**Figure 6B**). Given that the molecular weight of the Lokiarchaeales ComdA monomer is 27.5 kDa, this provides evidence that Lokiarchaeales ComdA monomers were homo-oligomerizing into either an octamer (220 kDa) or nonamer (247.5 kDa). This assembly was further analyzed using differential scanning fluorimetry to determine the relative stability of the complex, which suggested a highly stable complex with a melting temperature of ∼65°C (**Figure 6C**). Together, these results established that the Lokiarchaeales ComdA most likely formed a homo-octameric ring structure, similar to those observed in *F. bacterium* [61].

We resolved the precise oligomeric state and 3D structure using cryo-EM to solve the 4.2 Å resolution structure of the Lokiarchaeales ComdA ring, revealing a stable homo-octameric ring structure (**Figure 6D**) and corroborating the results of the SEC and DSF analyses. While the precise oligomeric state differs from the eukaryotic form (8 vs 10 subunits), a comparison of subunit packing in the Lokiarchaeales homo-octamer to the *H. sapiens* hetero-decamer (PDB 8F2U) [27] demonstrates that the general packing and subunit organization of the rings are conserved across phylogenetic domains **(Figure 6E)**.

### Homo and heteromeric COMMD subunits pack similarly around two ancestral interfaces

We compared the structure of the Lokiarchaeales ComdA homo-octomer to the *H. sapiens* hetero-decamer and observed strong overall similarities in subunit packing **(Figure 7A)**. Alignments of Lokiarchaeales ComdA homodimers within the complex to corresponding eukaryotic COMMD heterodimers **(Figure 7B)** demonstrate that the C-terminal binding interactions between monomers are well-conserved despite variation in the N-terminal domains, whose angles relative to the central assembly varied across eukaryotic subunits, with some proteins (e.g. COMMD6) deleting the N-terminal region altogether. This conservation of packing interactions despite complex heteromerization over deep evolutionary time is consistent with a mechanism of gene duplication and divergence while nonetheless retaining protein interaction specificity during the transition towards complex heteromerization occurring along the path of eukaryogenesis.

**Figure 7.**
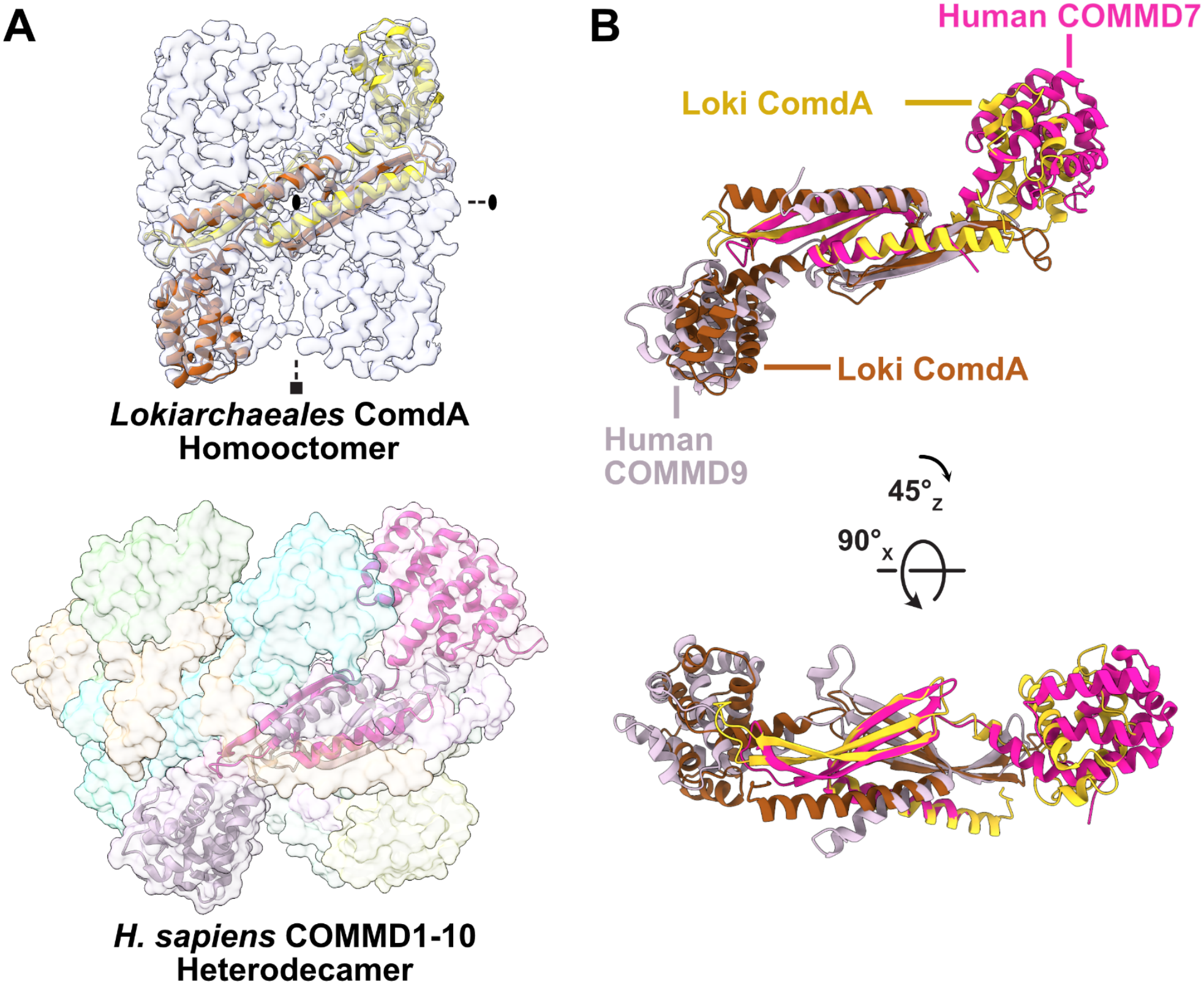
Lokiarchaeales ComdA homomeric subunit-subunit interactions mirror those between heterologous human COMMD subunits. **(A)** Comparison of Lokiarchaeales and *H. sapiens* COMMD oligomers. **(B)** Comparison of protein interactions between pairs of representative COMMD subunits from Lokiarchaeales and *H. sapiens*.

To investigate this further, we conducted a multiple sequence alignment of COMMD homologs derived from *H. sapiens*, *M.musculus*, *D. discoideum*, Heimdallarchaeia, and Lokiarchaeales **(Figure 8A)**. In doing so, we identified deeply conserved residues associated with the subunit-subunit interfaces of the COMMD belt, defined as residues 120 - 210 (Lokiarchaeales residue numbering) and lacking the N-terminal domains that project out of the central ring **(Figure 8B)**. We see a strongly conserved hydrophobic core comprising valine, leucine, isoleucine, and phenylalanine residues at positions 179, 182, and 186 (centered on a two-fold symmetry axis; see **Figure 7**) that is preserved across the Asgards with the mammalian and slime mold COMMDs (**Figure 8C**), suggesting that this key helix-helix packing interface has been selectively maintained since the prokaryotic ancestors of COMMD throughout the eukaryotic gene duplication and complex heteromerization process.

**Figure 8.**
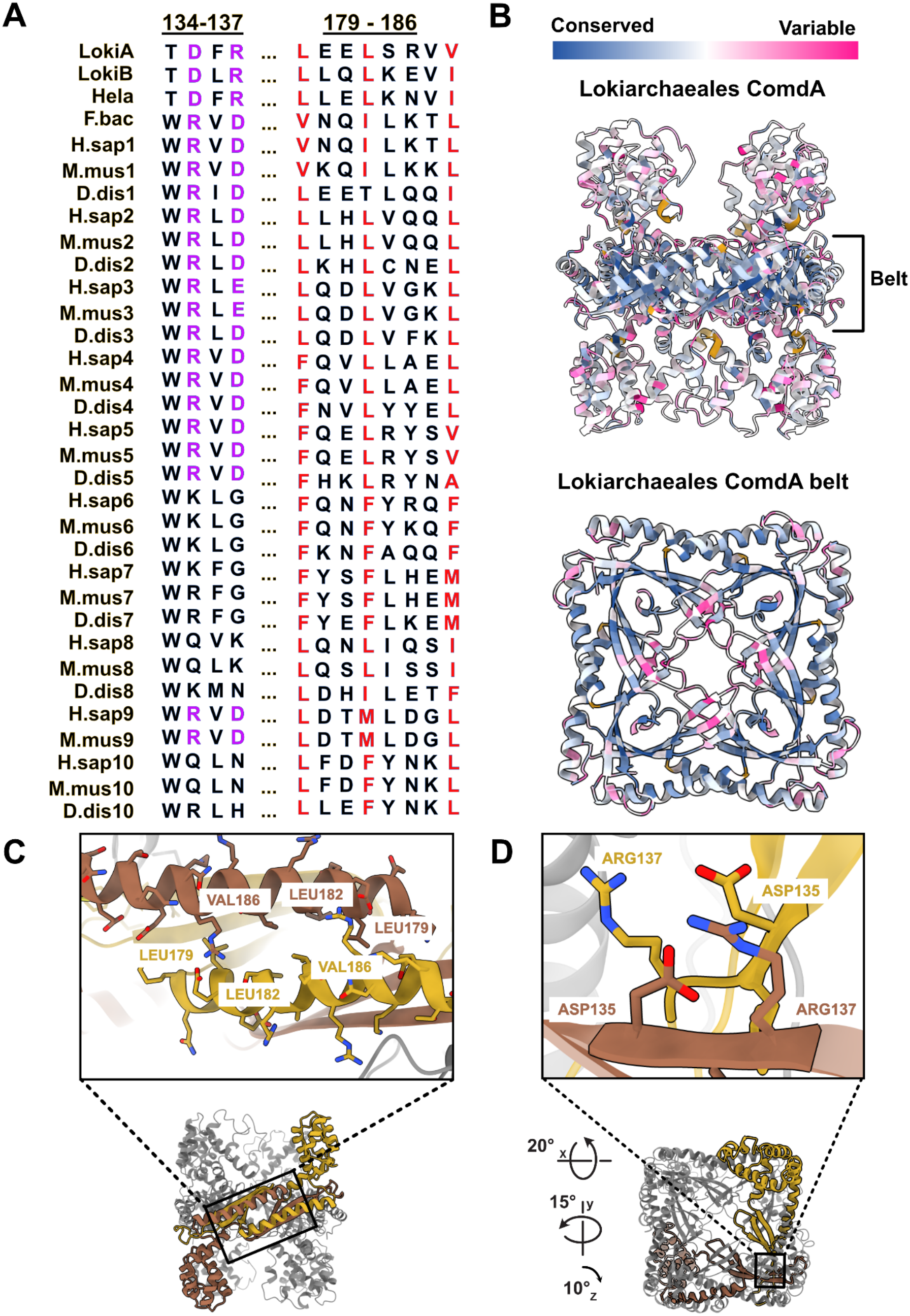
Conservation of COMMD subunit packing around two ancestral interfaces. **(A)** Multiple sequence alignment of COMMD monomers across species. Names are delineated by species rather than COMMD protein. Conserved salt-bridge forming pairs in purple and conserved hydrophobic residue motifs in red. **(B)** Visual representation of highly conserved residues applied to the Lokiarchaeales ComdA structure showing a region of higher conservation around the “belt” region of the COMMD ring. Undefined conservation is represented in orange. **(C)** Hydrophobic residue packing between adjacent subunits at the core of the COMMD belt. **(D)** Highly conserved aspartic acid-arginine interactions between adjacent COMMD subunits at the corners of the ring.

Additionally, we identified a cluster of polar residues residing at the other main subunit-subunit interaction interface in the COMMD belt, centered on residues 135 and 137. In particular, we observed a highly conserved aspartic acid (or glutamic acid)-arginine interaction in bacteria and eukaryotes, including cases of reciprocally substitutions of these residues in Asgard archaeal lineages **(Figure 8D)**. A subset of eukaryotic COMMD subunits substitute alternative polar residues at these positions (e.g. lysine, glutamine, and asparagine), although in several cases break the trend with glycine (in human COMMD6, 7, 8, and 10). Thus, the electrostatic interactions formed by these residues are preserved across lineages, despite changes in sequence or residue position.

## Discussion

In this paper, we considered the impact of genome expansion during eukaryogenesis on protein assemblies. In general, prokaryotic genomes tend to be smaller and with fewer numbers of duplicate genes than eukaryotic genomes, but numerous paralogous gene families expanded following eukaryogenesis [62]. As proteins encoded by paralogs show a tendency to preferentially interact, presumably due to homomeric interaction partners retaining their ability to interact following gene duplication [11], paralogous gene family expansions should naturally promote the evolution of hetero-oligomeric protein assemblies, as illustrated in **Figure 9**. These interacting paralogs can then be subsequently further specialized, including by the formation of paralog-specific binding sites for recruiting additional interacting proteins, leading to the formation of extended protein complexes. Thus, genome expansion is expected to play a direct role in the evolution of multi-protein assemblies.

**Figure 9.**
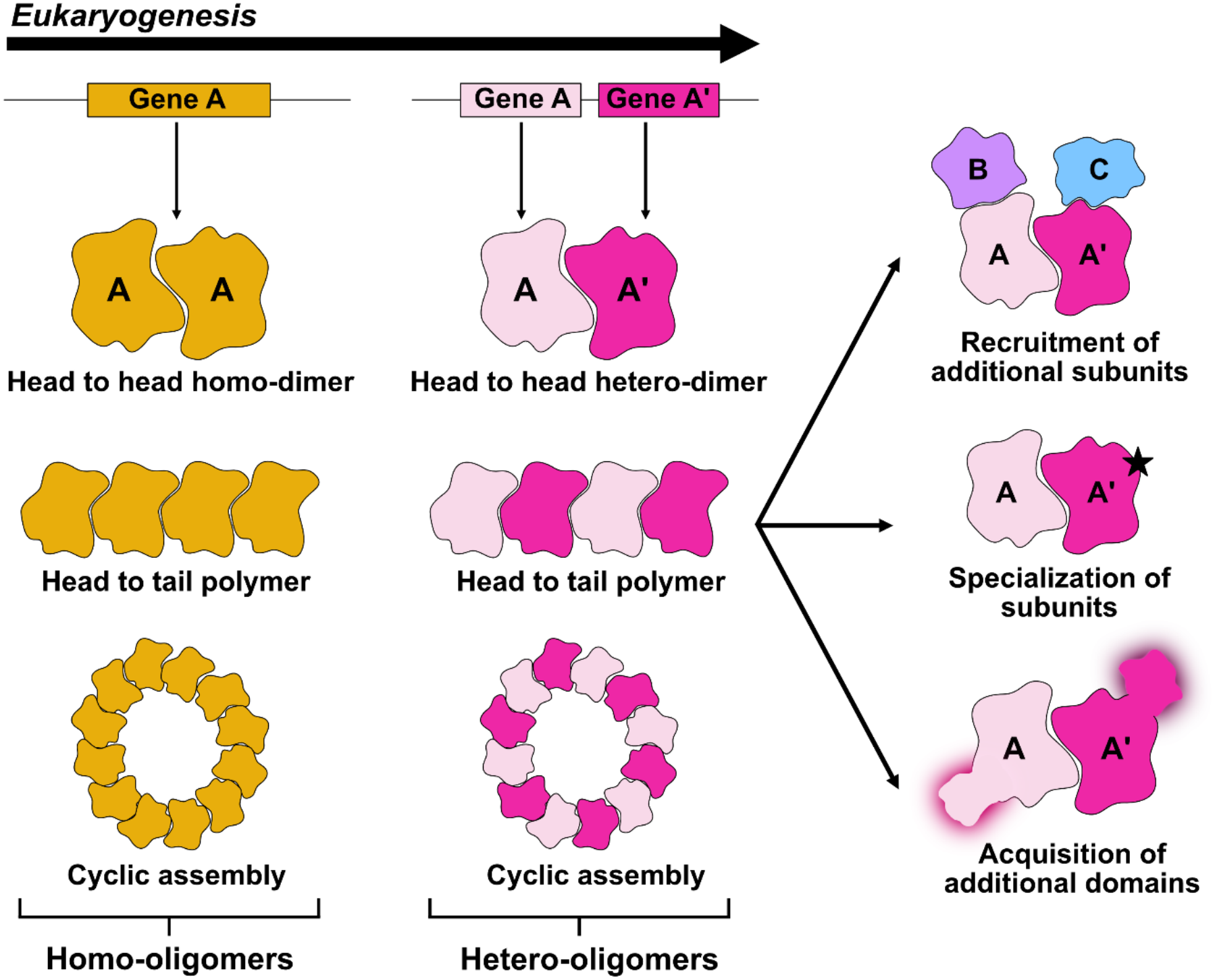
A model of protein complex evolution accompanying early eukaryotic evolution. For prokaryotic proteins capable of homomeric interactions, gene duplication events occurring through the course of early eukaryotic evolution may have led to heteromeric assemblies that could subsequently increase in complexity as paralogous subunits gained domains, functional novelty, and additional binding partners.

By the use of a simple computational screen based entirely on identifying cases of gene family expansions in representative eukaryotes relative to paired prokaryotes, we were able to catalog numerous instances of hetero-oligomerization, including the 20S proteasome, minichromosome maintenance (MCM) complex, and thermosome/CCT complex. While the algorithm did not explicitly test for protein interactions, post hoc investigation shows that the rate of complex heteromerization is sufficiently high that many of the candidates could be confirmed either from literature or structural modeling. Therefore, a purely phylogenetic analysis of gene expansion accompanying eukaryogenesis is oftentimes a useful signal for detecting hetero-oligomerization.

How many such cases should we even expect? To determine how common this phenomenon is, we can estimate a rough upper bound on the number of heteromeric assemblies consisting of homologous human proteins. For the ∼20,000 human protein-coding genes, only 954 orthologous protein groups contain at least 4 human genes. (Here, we are using definitions from the eggNOG database and considering only the root level of the orthogroup hierarchy.) The overall number of human protein complexes composed of at least 4 homologous subunits cannot be larger than this value, except due to differing definitions of homologous families. Moreover, only 136 of these orthogroups represent evolutionarily ancient gene family expansions that date back to LECA or earlier (specifically, they include at least 4 distinct eukaryote-level eggNOG orthogroups independently estimated to date to LECA [63]). We thus expect the number of human complexes that arose from a homomeric to heteromeric transition at or before the early diversification of eukaryotes not to be much larger than this number, again perhaps varying with alternate definitions of orthogroups and gene ages. Our estimates of such cases from the graphical algorithm thus represent around 29% (39/136) of this rough upper bound and suggest such assemblies are easily detected, even without the algorithm having any explicit knowledge of physical protein assemblies. Notably, reversing the graphical algorithm to search for expansions on the prokaryotic lineages rather than the eukaryotic lineages returns only 5 cases for these same pairings of human and prokaryotic species, none of which had evidence in the literature or STRING database for participating in a hetero-oligomeric protein assembly, although several were known to form homomeric assemblies (e.g. [64,65]). These data thus reflect a general directional bias favoring hetero-oligomerization in eukaryotes rather than prokaryotes.

Asgard archaea occupy a transitional family prior to eukaryogenesis as the phylogenetically closest prokaryotes to extant eukaryotes. Hence, we specifically investigated cases of complex hetero-oligomerization using comparisons to Asgard genomes and detected additional instances of complex heteromerization, such as the MutS and SPFH family complexes. To expand upon the analysis of Asgard archaea beyond literature and computational structure prediction, we experimentally tested the specific case of the Lokiarchaeales ComdA ring. COMMD was initially identified as primarily or exclusively restricted to eukaryotes but was nonetheless subsequently found in prokaryotes [52,61] and provides an interesting data point regarding complex heteromerization accompanying eukaryogenesis. Both size exclusion chromatography and cryo-EM confirm that Lokiarchaeales ComdA homo-oligomerizes into a symmetric D_4_ octamer, thus matching the expectation for a simpler prokaryotic homo-oligomer, despite occurring in a close relative of the ancestral eukaryotic host cell.

It is important to note that this analysis is not without limitations, particularly in regards to the computational screen. While this analysis was effective at prioritizing examples that could be then further evaluated for evidence of being true protein assemblies, the screening algorithm still had several deficits that might be addressed in future iterations. Foremost, it is important to note that gene expansion does not always correlate to complex heteromerization, as, for example, instead leading to instances of subfunctionalization. Examples such as the SPFH-family proteins demonstrate that an increase in gene copies can allow for proteins to be specific to particular cellular processes, rather than assembling together into a hetero-oligomeric assembly that resembles the homo-oligomeric homologs. The associated computationally predicted assemblies (mutS and SPFH-family proteins) are a potential model for how these proteins interact, but would need experimental validation in order to draw a definitive conclusion. A second major caveat of this analysis is that certain well-documented examples of complex heteromerization could not be identified (**Table 1**) due to the algorithm’s reliance on predefined orthogroups (in our case, from the eggNOG database). Instances in which gene families do not map back to a single rootOG cannot be detected in our analysis, introducing false negatives, such as for the Commander complex. The algorithm’s false discovery rates also tended to be high, pointing to improvements to be made in the scoring of hits. Finally, we lack comprehensive known gold standard sets for any formal measurement of precision and recall, relying instead on null models to determine significance and post hoc verification of hits by literature or subsequent experiments.

Future approaches could more directly incorporate PPIs for a more stringent screen of which instances constitute true complex heteromerization rather than simply gene expansion. This work could also be expanded upon by leveraging the computational screen to analyze more prokaryote-eukaryote pairings in a high-throughput manner. The current identification of complex heteromerization was conducted on a limited number of pairings and required confirmation through literature searches. Applying more stringent conditions to a larger sample size might also identify localized trends within species, rather than the permissive conditions that were used for discovery to ultimately investigate the eukaryotic complexity beyond this analysis. Additionally, although the Lokiarchaeles ComdA octomeric assembly is supported by DSF, SEC, and cryoEM, this assembly is still a recombinant protein assembly with a purification tag and lacks potential native interaction partners. Due to this, further studies on native assemblies will ultimately be required to confirm the biological assembly state of these COMMD homologs.

Despite these limitations, this analysis recaptures well-documented instances of complex heteromerization across various pairings of prokaryotes and eukaryotes. This analysis investigates the overarching trend that protein complexes transition towards hetero-oligomeric assemblies in eukaryotes. The mechanisms underpinning this trend are rooted in the genome expansion associated with eukaryogenesis, reflecting the notion that eukaryotic genomes tend to exhibit an increased tolerance for multiple gene copies, without being constrained by the purifying selection forces that keep prokaryotic genome sizes small. In this framework, the paralogous genes that arise from gene duplication events may be retained and exhibit preferential interaction, resulting in hetero-oligomeric assemblies. The proteins within these assemblies often diverge across evolutionary time as paralogs accumulate mutations, allowing for subfunctionalization and neofunctionalization. In these ways, hetero-oligomeric complexes have become an additional signature property of eukaryotes.

## Methods

### Data curation

Root (179M associations), Bacteria (134M associations), Eukaryota (39M associations), Archaea (2M associations) OG membership files were obtained from the eggNOG 5.0 database generated by Bork lab at the European Molecular Biology Laboratory (http://eggnog5.embl.de/#/app/home). *H. sapiens* (string id: 9606) and *C. reinhardtii* (string id: 3055) annotations were generated using the STRING database [66]. *M. tuberculosis* (taxid: 419947), *T. acidophilum* (taxid: 273075), *S. solfataricus* (taxid: 273057), *A. fulgidus* (taxid: 224325), *A. thaliana* (taxid: 3702) annotations were obtained from the eggNOG 5.0 database sequence aliases [67]. LECA protein-protein interactions (109,466 associations) were obtained from https://zenodo.org/records/19701798 [36]. The human protein-protein interactions (1,967,778 associations) were downloaded from huMAP 3.0 [35]. Asgard rootOG, prokOG, and COMMD sequences were provided by the Baker lab at UT Austin, available from https://figshare.com/s/adfec4c8d101ef774355 [52]. Phylogenetic analysis was conducted using the following UniProt sequences: MCM Accession numbers: (*H. sapiens*) P49736, P25205, P33991, P33992, Q14566, P33993; (*S. cereviseae*) P29469, P24279, P30665, P29496, P53091, P38132; (*A. thaliana*), Q9LPD9, Q9FL33, Q0WVF5, O80786, F4KAB8, P43299; (M. thermautotrophicus) O27798; (*A. fulgidus*) AF0517; (*S. solfataricus*) Q9UXG1. COMMD accession numbers: (*H. sapiens*) Q8N668, Q86X83, Q9UBI1, Q9H0A8, Q9GZQ3, Q7Z4G1, Q86VX2, Q9NX08, Q9P000, Q9Y6G5; (*M. musculus*) Q8K4M5, Q8BXC6, Q63829, Q9CQ02, Q8R395, Q3V4B5, Q8BG94, Q9CZG3, Q8K2Q0, Q8JZY2; (*D. discoideum*) Q54DR0, Q54P14, Q54QK4, Q550I8, Q86IW8, Q54MA5, Q86I14, Q54CU8, Q554G3. All protein sequences and relevant information was extracted from Universal Protein Knowledgebase [68]. The *F. bacterium* COMMD sequence was extracted from PDB file 9Q6A [61].

### Null and observed models for known LECA or human PPIs

Orthologous group mappings are generated from eggNOGv5 members files. Species identifiers were used to extract protein identifiers in root (members_1) and eukarya (members_2759) files for *A. thaliana* (taxid: 3702), *C. reinhardtii* (taxid: 3055), and *H. sapiens* (taxid: 9606). Protein identifiers common between root and eukarya member files were used to map species-specific root-eukOG associations to generate an Observed model. Null models were generated by randomly shuffling eukOGs between different rootOGs across 50,000 iterations while maintaining the number of eukOGs associated with each root. The protein-protein interaction (PPI) density was calculated for each rootOG as the number of observed interactions (from LECA map) divided by the total number of possible unique eukOG pairs. This calculation was performed for the Null and Observed models using Python with results visualized in R.

Null and observed models for known human PPIs were calculated in the same manner but with the following modifications: eggNOG species identifiers were used to extract protein identifiers in root (members_1) for H. sapiens. Protein identifiers were annotated using *H. sapiens* using STRING annotations to create rootOG-human gene associations to generate an Observed model. The Null model was generated by randomly shuffling genes between different rootOGs across 50,000 iterations while maintaining the number of genes associated with each root. The protein-protein interaction (PPI) density was calculated for each rootOG as the number of observed interactions (from huMAP 3.0) divided by the total number of possible unique gene pairs.

### Phylogenetic analysis of paralogs

Phylogenetic analysis was conducted by extracting the appropriate protein sequences and collating into a FASTA file. Multiple sequence alignment was performed on these sequences using MAFFT (v7.505) [69], and gaps were trimmed using clipkit (v2.2.4) gappy mode [70]. Gene species trees were created using IQ-TREE2 using (2.0.7) based on 1000 bootstrap inferences and optimized by Nearest neighbor interchange [37], resulting tree was visualized using iTOL (v7) [38].

### Computational screen for complex evolution

Orthologous group mappings are generated from eggNOGv5 members files. Species identifiers are used to extract protein identifiers in root (members_1), bacterial (members_2), archaeal (members_2157), and eukarya (members_2759) files. Protein identifiers common between root and eukarya members files are used to map species-specific root-eukOG associations; rootOGs are retained only if associated with ≥ 4 eukOGs. Protein identifiers common between root and bacteria or archaeal members files are used to map species-specific root-prokOG associations, rootOGs are retained only if associated with ≤ 3 prokOGs. For Asgard archaea screening, parameters for rootOG identification were relaxed from ≥ 4 euKOGs to ≥ 3 eukOGs. Root-eukOG and root-prokOG expansions are merged on shared rootOGs. RootOGs associated with eukOGs or prokOGs associated with > 5 genes are removed to avoid highly expanded gene families. Eukaryotic protein identifiers are annotated using previously generated annotation files. The resulting table is converted to a multipartite edge table containing rootOG-eukOG, rootOG-prokOG, eukOG-eukaryotic gene, and prokOG-prokaryotic gene edges. This edge table is used to generate a graph modeling language (gml) file which is visualized in Cytoscape(v.3.10.4). Tools used are python(v3.10.18), pandas(v2.3.3), networkx(v3.4.2), argparse(v1.1), logging(v0.5.1.2), sys(v3.10.18).

### Null model for protein complex identification

Null models were generated by applying the previous shuffling function used in the PPI density calculations to the screening algorithm. Eukaryotic genes to eukOG assignments were randomly shuffled 50,000 times, while preserving the number of gene associations per eukOG. These shuffled associations were used when constructing subnetworks via the previously described complex heteromerization screening algorithm. Unique rootOGs that were identified under this Null model were counted to calculate the FDR of each eukaryote-prokaryote pairing.

### Metagenomic mining for Lokiarchaeales COMMD orthologs

To identify candidate COMMD-domain proteins within the Lokiarchaeales metagenome-assembled genome (MAG) Lokiarchaeales YT1_065__00452 [3] a tiered sequence- and structure-based search strategy was employed. Initial sequence similarity searches were performed against all predicted proteins encoded by the MAG using DIAMOND BLASTP [71] with previously characterized eukaryotic COMMD protein sequences as queries. Searches were conducted using both stringent (90% query coverage) and relaxed (60% query coverage) thresholds; however, no significant sequence homologs were detected, consistent with the expected high sequence divergence of COMMD family proteins. Because remote homologs were unlikely to be identifiable by sequence similarity alone, all predicted proteins encoded by the MAG were subjected to structural prediction using ESMFold [72] via an in-house pipeline (https://github.com/zeeboe/sakura). Predicted structures were then compared against both the AlphaFold model of human COMMD protein Q7Z4G1 (UniProt/AlphaFold DB) and the experimentally determined crystal structure (PDB: 8F2U) using Foldseek (van Kempen et al. 2024). The highest-scoring candidate identified in both searches was Meg19_1012_Bin_228_scaffold_27102_144_3 (Foldseek e-value=1.13×10⁻⁵; sequence identity=12.6%), followed by Meg19_1012_Bin_228_scaffold_10435_90_3 (e-value=1.98×10⁻³; sequence identity=9.8%). To determine whether these candidate proteins were conserved across related Asgard archaeal genomes, each candidate sequence was queried against a larger Asgard protein database [73,74] using ASTP. A search requiring ≥90% sequence similarity identified two identical homologs within the MAG D4998_C1112_H1_Bin_443, while a subsequent search using a relaxed ≥60% similarity threshold identified an additional homolog exhibiting approximately 85% amino acid identity to the lower-scoring Foldseek candidate. These proteins were retained as candidate COMMD homologs for downstream analyses.

### Lokiarchaeales ComdA protein expression and purification

A Lokiarchaeales COMMD-like protein (Meg19_1012_Bin_228_scaffold_27102_144_3; aka ComdA) was selected based on structural modeling, which suggested the potential to homo-oligomerize (**Supplemental Table 2**). The protein sequence was codon optimized for expression in E. coli via TWIST biosciences. A 6x-C-terminal His tag was added to this protein sequence, built into a pET-28a(+) expression vector, and ordered from TWIST biosciences. This construct was transformed into BL21-DE3 cells and grown in Luria Broth prior to induction as seed culture at 37C. Seed culture was then diluted to a 1:100 ratio into Terrific Broth supplemented with kanamycin (50ug/mL). Cultures were grown at 37C until an optical density of 0.4 – 0.6. Cells were subsequently induced with 0.1mM IPTG for 16 hours or overnight at 18C. Cells were harvested via centrifugation at 5000G for 25 minutes at 4C. Cell pellets were resuspended in 30mL of resuspension/lysis buffer (25mM Tris pH 7.5, 500mM NaCl, 5% glycerol, 20mM imidazole). Resuspended cells were sonicated using 40% amplitude for 4 minutes total sonication time in cycles of 1 second on and 2 seconds off. Cell lysate was clarified through ultracentrifugation at 35000G for 30 minutes at 4C. For purification, 5 – 10 mL gravity columns were prepared with a 1 mL bed of Ni-NTA resin (Thermo). Columns were equilibrated with 20 column volumes of Resuspension buffer and 5 column volumes of Wash buffer (25 mM Tris pH 7.5, 1M NaCl, 5% glycerol, 20 mM imidazole). Clarified cell lysate was run through this column, and eluted using 5 column volumes of Elution buffer (25mM Tris pH 7.5 500mM NaCl, 5% glycerol, 250mM imidazole). Eluted protein was concentrated using an Amicon Ultra-15 Centrifugal Filter MWCO 10,000 spin filter and desalted into storage buffer (25mM Tris-HCl, 100mM KCl, 10% glycerol, 1mM DTT).

### Size exclusion chromatography of Lokiarchaeales ComdA

ComdA was purified as described above. The oligomeric state of the proteins was evaluated using HiLoad 16/600 Superdex 75 prep grade columns (Cytiva). Concentrated protein samples were injected onto the columns using a Bio-Rad chromatography system. Elution was carried out at a flow rate of 0.8 mL/min with a running buffer comprised of 25 mM Tris-HCl pH 7.5, 100 mM KCl, 1mM DTT at 4°C. UV absorbance at 280 nm was monitored with a Bio-Rad detector to track the elution profiles. Molecular weights were calculated based on the calibration curve for elution volumes versus the logarithm of the molecular weight of Gel Filtration Standard (Bio-Rad). Fractions were collected for further analysis, and the molecular weights of the protein in solution was determined using a previously established calibration curve to assess its oligomeric state. Following size exclusion chromatography, protein was concentrated to 3 mg/mL for subsequent Cryo-EM grid preparation.

### Differential scanning fluorimetry of Lokiarchaeales ComdA

A Roche Light Cycler 480II was used for differential scanning fluorimetry (DSF) assay. SYPRO Orange dye (Thermo Fisher Scientific, 5,000x in DMSO) was used for fluorescence emission. The reaction was prepared in a total volume of 20μL with a final protein concentration of 10 μM. The dilution buffer used was identical to the gel filtration buffer, consisting of 25 mM Tris-HCl pH 7.5, 100 mM KCl, 1mM DTT. SYPRO Orange dye (5,000x stock solution) was added to the reaction mix at a final concentration of 4x. The mixture was placed in a 96-well plate designed for a real-time PCR instrument (Life Technologies), thoroughly mixed, incubated for 10 min at room temperature, and then centrifuged at 2,000xg for 5 min. The assay plate was placed into a Roche Light Cycler 480II to obtain a pre-programmed experimental melting curve with target temperature set for 95℃, retention time set at continuous, and ramp rate at 0.04°C/second. The melting temperature (Tm) of the protein was determined from the inflection point of the fluorescence transition, represented by the extremum of the first derivative for each replicate.

### Cryo-EM grid preparation and data collection

Freshly glow-discharged C-flat holey carbon 1.2/1.3 300 mesh grids were used for cryo-EM data collection. For Lokiarchaeales ComdA, a final concentration of 3 mg/ml in 25 mM Tris-HCl pH 7.5, 100 mM KCl, 1mM DTT was loaded onto grids. Grid vitrification was performed in liquid ethane using Vitrobot Mark IV plunge freezer (Thermo Fisher), using a 3μL sample application, 100% humidity, 4°C, plus 1 blot force and 6s blot time. After freezing, grids were stored immediately under liquid nitrogen until image acquisition.

Cryo-EM data for Lokiarchaeales ComdA was acquired using a Glacios cryo-TEM (Thermo Fisher) operated at an acceleration voltage of 200KV, equipped with Falcon 4i direct detector. A total of 4,592 movies, at 150,000x magnification, with a pixel size of 0.94Å per pixel and a total exposure dose of 60 e/ Å^2^, within a target defocus range from -2.5 to – 0.8 µm.

### Cryo-EM data processing

Cryo-EM data processing was performed in CryoSPARC v4.7.1 using the University of Texas at Austin remote web access desktop environment. A total of 4,592 movie stacks were imported and subjected to motion correction and CTF estimation. After micrograph curation, 1,005 high-quality micrographs were retained for downstream analysis. Blob-picked with a particle diameter range from 100 Å to 160 Å yielded 463,560 initial particle images. Following multiple rounds of 2D classification, four high-quality classes comprising 130,534 particles were selected for subsequent reconstruction steps. *Ab initio* reconstruction and heterogeneous refinement were performed to separate structurally homogeneous particle populations without applying symmetry. Iterative rounds of non-uniform (NU) refinement were performed with D4 symmetry imposed, resulting in 43,182 particles. Further 3D classification identified five classes, yielding a final dataset of 29,279 particles for high-resolution refinement. Local refinement with D4 symmetry and a soft mask produced a final map at an overall resolution of 3.89 Å, based on the gold-standard Fourier shell correlation (FSC) criterion of 0.143. An initial model was built into this map using Model Angelo [75] and refined in Phenix [76]. The cryo-EM data collection, processing workflow, and refinement statistics are summarized in **Supplementary Table 3** and **Supplementary Figure 1**.

### Residue conservation mapping

Multiple sequence alignments were performed using the COMMD sequences from *H. sapiens*, *M. musculus*, *D.discoideum*, *F. bacterium*, Lokiarchaeales, and Helarchaeales (sequence identification described in Data Curation) using MAFFT (v7.505) [69]. The multiple sequence alignment and the Lokiarchaeota ComdA structure were analyzed using the evolutionary conservation tool Consurf [77]. The residue conservation grades resulting from this analysis were used to color the corresponding residues in the Lokiarchaeales ComdA structure using ChimeraX [78].

### RootOG to eukOG expansion in humans

RootOG delineations were pulled from eggNOG mapper [67]. EukOG delineations were taken from the LECA map (LECA 10k OG set) that were confirmed with Dollo parsimony and either Wagner parsimony or phylogenetic reconstruction [63]. RootOG-human gene associations were mapped and filtered to rootOGs that had expanded to four or more genes netting 954 unique rootOGs. RootOG-eukOG associations were mapped through human genes and then filtered to those that had expanded to 4 or more eukOGs netting 136 unique rootOGs.

## Data/Code availability

Code is available from https://github.com/zeeboe/sakura

Lokiarchaeales ComdA PDB accession number: dataset ID: D_1000308445 and PDB ID: 36DP

## Acknowledgements

The authors thank Angel Syrett and the NIAID NIH BioArt Source (bioart.niaid.nih.goc/bioart/234) for species illustrations. Research was funded by grants from the National Institute of General Medical Sciences R35GM122480 (to E.M.M.) and Welch Foundation (F-1515 to E.M.M.), with additional support generously provided by Tito’s Handmade Vodka. The authors acknowledge the Texas Advanced Computing Center at The University of Texas at Austin for providing high-performance computing resources that have contributed to the research results reported within this paper.

---

**Supplemental Table 1.** References supporting Table 1.

| **Protein Complex** | **Typical Prokaryotic Architecture** | **Typical Eukaryotic Architecture** |
|---|---|---|
| **Serine palmitoyltransferase** | [76] | [79,80] |
| **GINS DNA replication complex** | [81,82] | [83,84] |
| **Thermosome (archaea) or CCT/TRiC chaperonin (eukaryotes)** | [23] | [48,85,86] |
| **Clamp loader / Replication Factor C** | [87–89] | [90–92] |
| **20S proteasome core complex** | [23,49,93–95] | [96,97] |
| **Minichromosome Maintenance (MCM) complex** | [19] | [18] |
| **Lsm (Sm-like) protein complexes** | [21,98] | [20,99] |
| **RecA (bacteria) / RadA (archaea) / RAD51 or XRCC3 (eukaryotes)** | [100,101] | [102–104] |
| **MutS complex** | [54] | [53] |
| **Commander/CCC COMMD core** | [3,61] | [26,27,30] |
| **Exosome** | [105–107] | [108] |
| **Prefoldin** | [109,110] | [111] |
| **19S proteasome ATPase complex** | [112,113] | [114–117] |
| **GMP Synthetase** | [118,119] | [120] |

**Supplemental Table 2.** AlphaFold3 modeling of Lokiarcheota COMMD assemblies.

| **Conformation** | **ipTM** | **ipSAE** |
|---|---|---|
| **ComdA homo-octomer** | 0.79 | 0.46 |
| **ComdB homo-octomer** | 0.87 | 0.61 |
| **ComdA homo-decamer** | 0.72 | 0.29 |
| **ComdB homo-decamer** | 0.79 | 0.42 |
| **ComdA/B hetero-octomer** | 0.50 | > 0.01 |
| **ComdA/B hetero-decamer** | 0.35 | > 0.01 |

**Supplemental Table 3.** Cryo-EM statistics of the Lokiarcheota ComdA homo-octamer.

|  | Lokiarchaeales ComdA homo-octamer |
|---|---|
| **Data collection and processing** |  |
| Magnification | 150,000 |
| Voltage (KV) | 200 |
| Electron Exposure (e<sup>-</sup>/A<sup>2</sup>) | 60 |
| Defocus range (µm) | 0.1~3.94 |
| Pixel size (Å) | 0.94 |
| Symmetry imposed | D4 |
| Program used | CryoSPARC |
| Initial micrographs collected (no.) | 4,592 |
| Final micrographs processed (no.) | 1,005 |
| Initial particle images (no.) | 463,560 |
| Final particle images (no.) | 29,279 |
| Map resolution (Å) | 3.89 |
| FSC threshold | 0.143 |
| **Refinement** |  |
| Model resolution range (0/0.143/0.5) (Å) | 3.87/4.20/5.25 |
| **Model Composition** |  |
| Non-hydrogen atoms | 12,344 |
| Protein residues | 1504 |
| **Bonds (RMSD)** |  |
| Bond lengths (Å) | 0.013 |
| Bond angles (°) | 2.074 |
| **Validation** |  |
| MolProbity score | 1.24 |
| Clash score | 0.68 |
| **Ramachandran plot** |  |
| Favored (%) | 90.93 |
| Allowed (%) | 8.80 |
| Outliers (%) | 0.27 |
| EMDB ID | EMD-77404 |
| PDB ID | 36DP |

## Supplemental Figures and legends

**Supplemental Figure 1.**
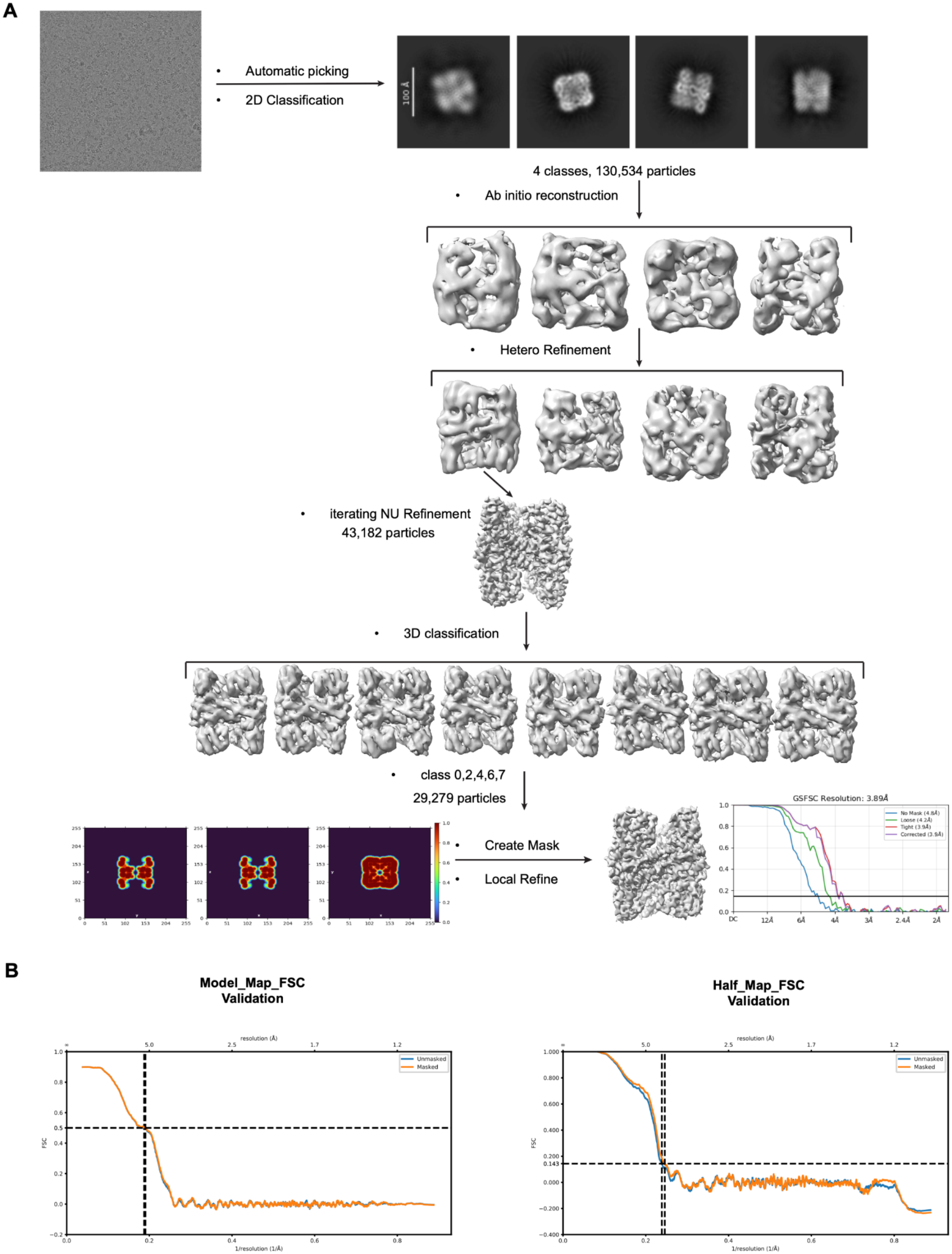
Cryo-EM processing workflow for the Lokiarcheota ComdA complex, showing EM density for stages along the reconstruction and statistics of the final reconstruction. (A) Data processing and refinement pipeline for the complex using cryoSPARC v4.5. The gold-standard Fourier shell correlation (GSFSC) curve is shown using an FSC threshold of 0.143, as calculated by cryoSPARC. (B) Model map and half map Fourier shell correlation curves for the final map.

